# Targeting ITGB1 Luminal A breast cancer: Deep learning-guided Design of Biomimetic Polypeptides from Saccharomyces boulardii FLO11

**DOI:** 10.64898/2026.11.25.769253

**Authors:** Matin Rezakhani, Leila Zolghadr, Abtin Behmardi, Mohsen YariFard, Nematollah Gheibi

## Abstract

**Background:** Luminal A is the most common subtype of breast cancer, but progression of disease due to remodeling of the tumor microenvironment (TME) remains a major clinical problem. While cell adhesion dynamics is important for this progression, a major pharmacological gap is the targeting of these structural networks with high-affinity, structurally stable therapeutic agents. Thus, Integrin beta-1 (ITGB1), a key regulatory hub in the coordination of the extracellular matrix, is an attractive but underexploited target for the development of new biomimetic approaches.

**Methods:** In this study, an integrated computational (in silico) pipeline was developed within a hypothesis-driven framework. The ITGB1 gene was prioritized based on existing oncological evidence; subsequently, its pathological dysregulation was confirmed through differential gene expression (DGE) analysis of bulk RNA-Seq data from the Luminal A subtype in the TCGA database, as well as Kaplan-Meier analysis. Following this targeted validation, we employed a rational design approach to create biomimetic polypeptides (BPPs) by repurposing the FLO11 adhesion domain (derived from the yeast Saccharomyces) to target the MIDAS motif within the ITGB1 protein. Candidate polypeptides were predicted computationally using strict spatial criteria (a 5-Å proximity threshold), and their binding affinity was estimated using the Pafnucy 3D convolutional neural network (3D-CNN) model.

**Results:** DGE analysis revealed significant downregulation of ITGB1 (log2FC = -0.84) in Luminal A primary tumor as compared to normal breast tissue. However, paradoxically, survival analyzes suggested that high ITGB1 expression is associated with poor clinical outcomes (HR=1.65, P=0.023). We computationally extracted interaction interfaces with a rigid 5-Å proximity restriction, maintaining sequence contiguity without any spatial gaps in pursuit of therapeutically neutralizing this aggressive phenotype. The Pafnucy 3D-Convolutional Neural Network (3D-CNN) based deep learning evaluation revealed the Biomimetic Polypeptide 1 (BPP-1), a structurally stable 87-amino acid scaffold as the best candidate with a highly favorable predicted binding affinity (pKd/pKi = 7.24).

**Conclusion:** This study validates the pathological significance of ITGB1 in Luminal A breast cancer and introduces FLO11-derived BPPs as potent, structurally optimized candidates for future in vitro therapeutic validation.

**GA:** 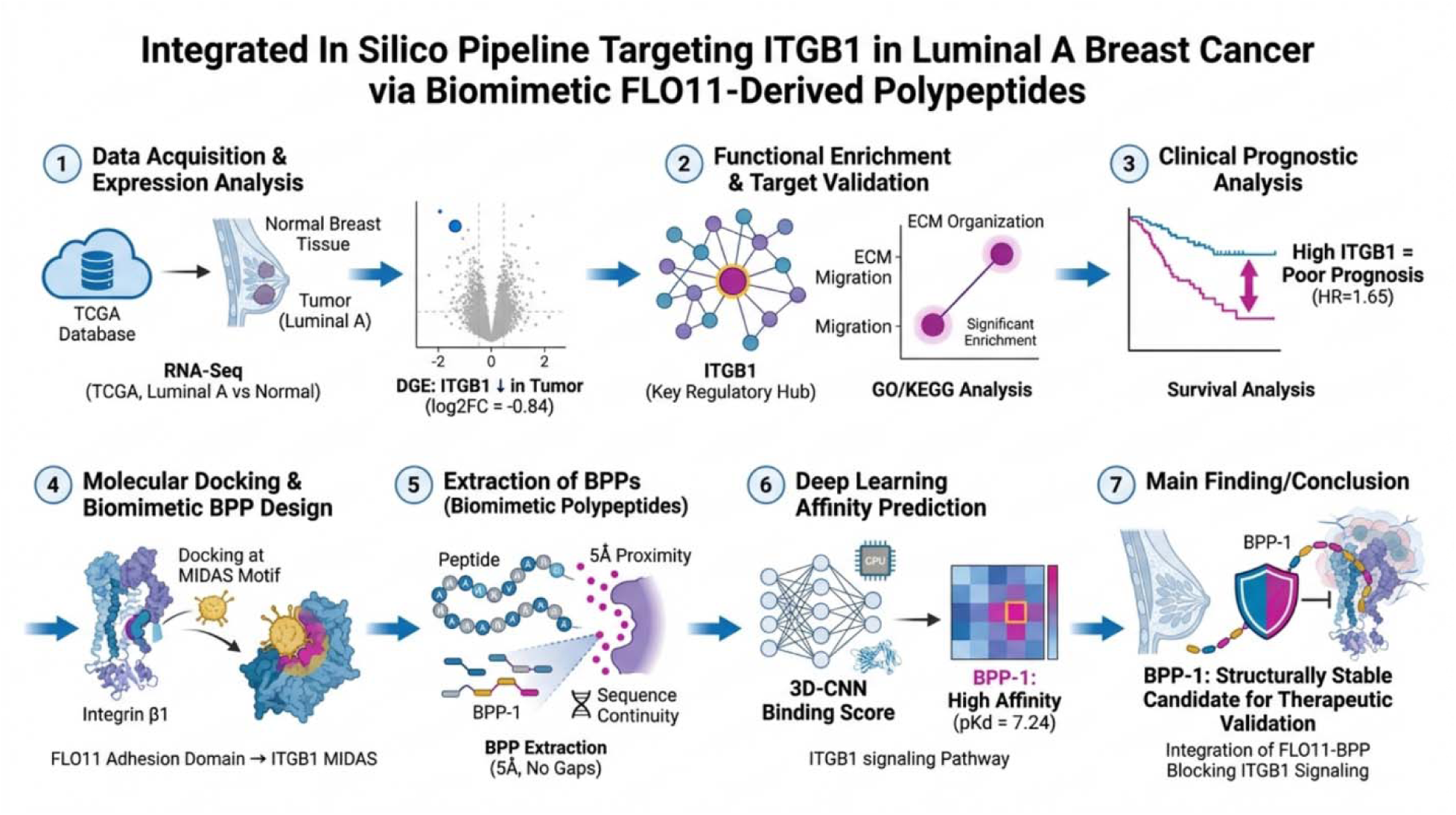

## Introduction

Today breast cancer is known to be a life threatening malignancy and a major cause of death from cancer [1]. By gene expression profiling four major subtypes have been identified for this heterogeneous disease [2], the most common being the luminal tumors. Luminal cancers can be further classified according to their proliferative activity and estrogen receptor (ER) signaling [3]. The Luminal A subtype is characterized by high expression of ER-related genes and low expression of proliferation-related markers [4, 5]. Breast cancer cell lines have been widely used in the last decades for experimental investigations to create accurate disease models. The MCF-7 cell line is the most established in vitro model for Luminal A breast cancer [6, 7]; thus, transcriptomic data derived from such representative models serve as a crucial baseline for accurate in silico simulations. In the quest for targeted therapeutics for such malignancies, recent research has increasingly turned to the design of peptide-based inhibitors against cell surface receptors, especially the integrin family. Recently, a computational pipeline has been evaluated for the ability to identify novel binding motifs for the α2β1 integrin [8]. Likewise, hybrid methods have employed phage display technology along with molecular docking to screen high-affinity peptides against breast cancer surface proteins such as Integrin αV [9]. However, these conventional approaches mainly rely on either endogenous extracellular matrix (ECM) motifs or random combinatorial peptide libraries. Moreover, the computational evaluation of these candidates has been conventionally based on traditional static docking scores that are often unable to accurately capture the complex binding dynamics and actual binding affinities of the peptide-receptor interactions. To overcome the inherent limitations of computational screening, modern bioinformatics is increasingly advocating for integrated pipelines of genomic or transcriptomic profiling and sophisticated structural engineering. Recent studies have successfully used comprehensive genome mining and omics-based approaches to discover and validate novel peptide scaffolds and biosynthetic clusters [10,11]. Once functional targets or scaffolds are identified, the field is rapidly moving beyond classical machine learning and docking [12]. In pioneering works [13,14], deep generative modeling, structural bioinformatics (e.g., Alpha Fold-Multimer and RF diffusion) and physics-informed deep learning architectures have been combined to engineer and optimize short bioactive peptides. In the present study, we harness these advanced predictive capabilities to introduce a highly integrated in silico pipeline anchored in a cross-species biomimetic strategy.

## 2. Materials and Methods

### 2.1. Study Design and Pipeline Overview

In this study, we employ a multi-stage in silico pipeline that incorporates differential gene expression analysis, functional enrichment of GO and KEGG pathways, molecular docking, extraction of biomimetic polypeptides from docking best clusters, neural network-guided scoring of biomimetic polypeptides(BPP). This integrated approach is designed to identify and therapeutically target key oncogenic drivers in Luminal A breast cancer. We chose Integrin β1 (ITGB1) as the main target based on our transcriptomic and functional screening. ITGB1 is a core essential transmembrane receptor mediating cell-extracellular matrix (ECM) interactions. In the particular context of luminal A breast cancer, ITGB1 dysregulation is profoundly involved in oncogenic signaling pathways driving microenvironment remodeling, cellular migration and metastasis (but it is context-dependent rather than uniformly pro-metastatic).

### 2.2. Data Acquisition and Differential Gene Expression (DGE) Analysis

We established a comprehensive in silico pipeline to map the broader transcriptomic landscape of Luminal A breast cancer and profile ITGB1 expression. Our core objective was extracting a robust, highly specific gene signature via comparative differential gene expression (DGE) analysis of primary Luminal A tumors and normal solid breast tissues. We executed all statistical modeling, and data visualizations natively within the R statistical computing environment [16] (version 4.5.2) using the RStudio Integrated Development Environment (IDE) [17]. RNA-Seq raw count data, generated via the STAR workflow [18,19], along with matching clinical annotations for Breast Invasive Carcinoma (BRCA), were retrieved directly from The Cancer Genome Atlas (TCGA) [20] using the TCGAbiolinks package (v2.38.0) [21]. Primary tumor samples clinically classified as the Luminal A subtype (based on PAM50 classification) were isolated and compared against normal solid tissue samples. The data was parsed and structured using the SummarizedExperiment package (v1.40.0) [22,23].

Using normal tissue as the reference level, differential gene expression (DGE) analysis was executed via the DESeq2 package (v1.50.2) [24]. The raw count matrix was pre-filtered to eliminate low-expression noise, strictly retaining genes that reached a sum count of 10 or more across a sample subset equal to the smallest group size. Computations were routed through parallel processing using the BiocParallel package (v1.44.0) [25]. To account for overdispersion and secure accurate log2 fold-change (LFC) estimates, the apeglm method (v1.32.0) [26] was implemented within the lfcShrink function. Output results were annotated to official Gene Symbols utilizing the AnnotationDbi (v1.72.0) [27] and org.Hs.eg.db (v3.22.0) [28] packages.

For data visualization, significance boundaries were established at an absolute log2 fold-change (|log2FC|) > 0.5 and an adjusted P-value (padj) < 0.05. The distribution of transcripts was mapped using EnhancedVolcano (v1.28.2) [29], explicitly highlighting *ITGB1* to pinpoint its position as a primary target of interest. Sample-level clustering was evaluated by subjecting count data to Variance Stabilizing Transformation (VST), followed by Principal Component Analysis (PCA) rendered via ggplot2 (v4.0.3) [30]. The expression profiles of the top 40 significant (ranked by adjusted p-value) along with ITGB1 were visualized using a row-scaled hierarchical clustering heatmap constructed with the pheatmap package (v1.0.13) [31], with hierarchical clustering disabled to ensure adherence to statistical ranking.

### 2.3. Functional Enrichment Analysis

To understand the biological significance of the differentially expressed genes (DEGs), Gene Ontology (GO) [32] and Kyoto Encyclopedia of Genes and Genomes (KEGG) [33] pathway enrichment analyses were conducted using the clusterProfiler package (version 4.18.4) [34]. The functional enrichment analysis was performed on Biological Processes (BP) to determine the main functional mechanisms modulated by the DEGs. Statistical significance was determined using the Benjamini-Hochberg [35] procedure with a threshold of adjusted P-value < 0.05. The enriched GO terms on the top were summarized and visualized by a dot plot. In addition, a gene-concept network (cnetplot) was constructed by the enrichplot package (version 1.30.5) [36] to visualize the complex relations between the identified DEGs and biological functions.

### 2.4. Survival Analysis and Target Selection

Following the functional enrichment analysis, the gene-concept network (cnetplot) identified *ITGB1* as a critical bridging node prominently coordinating key biological processes, including extracellular matrix organization and cellular migration. To clinically validate the significance of this specific target, a Kaplan-Meier survival analysis [37,38] was conducted to evaluate the predictive prognostic value of ITGB1 in individuals diagnosed with Luminal A breast cancer.

### 2.5. Protein Preparation and Molecular Docking

To establish a biomimetic template, Molecular docking was conducted at the MIDAS (Metal Ion-Dependent Adhesion Site), as this region is critical for ligand recognition and integrin activation. Its ability to coordinate divalent metal ions underpins receptor–ligand binding, making it a key determinant of integrin function [39].

Crystal structure of integrin β1 was retrieved from the Protein Data Bank (PDB ID = 3G9W) [40]. Prior to docking, non-essential structural components that are not directly involved in the formation of the MIDAS motif (Chain C and A) were removed by Auto Dock Tools 1.5.7[41] to reduce structural complexity and focus the docking calculations on the biologically relevant binding region. Also, water molecules have been removed, and polar hydrogens have been added.

The N-terminal adhesive domain of FLO11 was selected as the Saccharomyces-derived protein for molecular docking analysis because of its established role in cell adhesion, biofilm formation, flocculation, and cell–substrate interactions [42] As a principal cell-surface adhesion FLO11 serves as a biologically relevant candidate for examining potential interactions with host adhesion-related receptors. A homologous structure from Saccharomyces cerevisiae was utilized as a surrogate model due to the absence of an experimentally resolved three-dimensional structure of FLO11 from Saccharomyces boulardii in the Protein Data Bank (PDB). This selection is supported by the close phylogenetic and genomic relationship between S. boulardii and S. cerevisiae, as S. boulardii is widely recognized as a strain within the S. cerevisiae species complex [43]. The crystal structure of the N-terminal adhesive domain of FLO11 (PDB ID: 4UYR) [42], which is the most thoroughly characterized adhesion-related region of the protein, was obtained from the Protein Data Bank for subsequent docking analyses. Polar hydrogens were added and water molecules were removed utilizing AutoDock Tools [41]. Protein–protein docking was carried out using the ClusPro web server [44]. The attraction site option was applied, with docking focused on the MIDAS region defined by the key residues Ser B134 and Asp B137, along with the coordinating Mg ion (MG B2003), which together form the core metal-binding environment. Focusing the search on this site increased the likelihood of identifying ligand poses that engage directly with the metal-coordinating residues and capture biologically relevant binding interactions.

### 2.6. Biomimetic Polypeptide Design and Extraction

To engineer bio-mimetic peptides capable of targeting ITGB1, the generated FLO11-ITGB1 docking conformations were utilized as structural templates. The three-dimensional interaction interfaces across these conformations were systematically processed using PyMOL (v3.1.1)[45] coupled with a custom script. Specifically, biomimetic peptides were computationally extracted by isolating FLO11 residues located within a strict spatial proximity of 5 Å from the ITGB1 binding interface. To ensure the structural viability and synthesis potential of the extracted therapeutic fragments, a rigorous sequence continuity constraint was applied during the extraction process; any peptide fragments containing sequence gaps or non-interacting spatial breaks—even a single amino acid—were strictly excluded. This comprehensive, structure-based extraction process yielded a finalized dataset of 71 distinct, continuous 3D peptide conformations specifically designed to antagonize the ITGB1 receptor.

### 2.7. Deep Learning-Guided Binding Affinity Prediction

To quantitatively evaluate and rank the binding efficacy of the 71 generated BPP, a 3D-Convolutional Neural Network (3D-CNN) framework, Pafnucy, was employed [46]. The spatial and atomic features of the 71 distinct peptide-ITGB1 complexes were extracted, and serialized into a Hierarchical Data Format (HDF) dataset. Pre-trained weights of the Pafnucy network were restored within a TensorFlow backend environment to process the structural grids. The neural network computed the non-covalent interaction dynamics and predicted the absolute binding affinity for each complex, expressed as pK_d_/pK_i_ scores. These deep learning-derived predictions were subsequently utilized to filter and prioritize the most stable, high-affinity peptide candidates for future in vitro biological validation.

## 3. Results and Discussion

### 3.1. Transcriptomic Profiles and Differential Gene Expression

PCA plot indicated the clear spatial separation of the two clinical cohorts. Normal Tissue (NT) and Primary Tumor (TP) samples clustered strictly within their respective 95% confidence ellipses, confirming the Luminal A subtype maintains a globally distinct baseline gene expression profile relative to normal breast tissue. The clustering verified the quality of the entire dataset and provided a good basis for the following analysis [Fig. 1].

**Fig 1.**
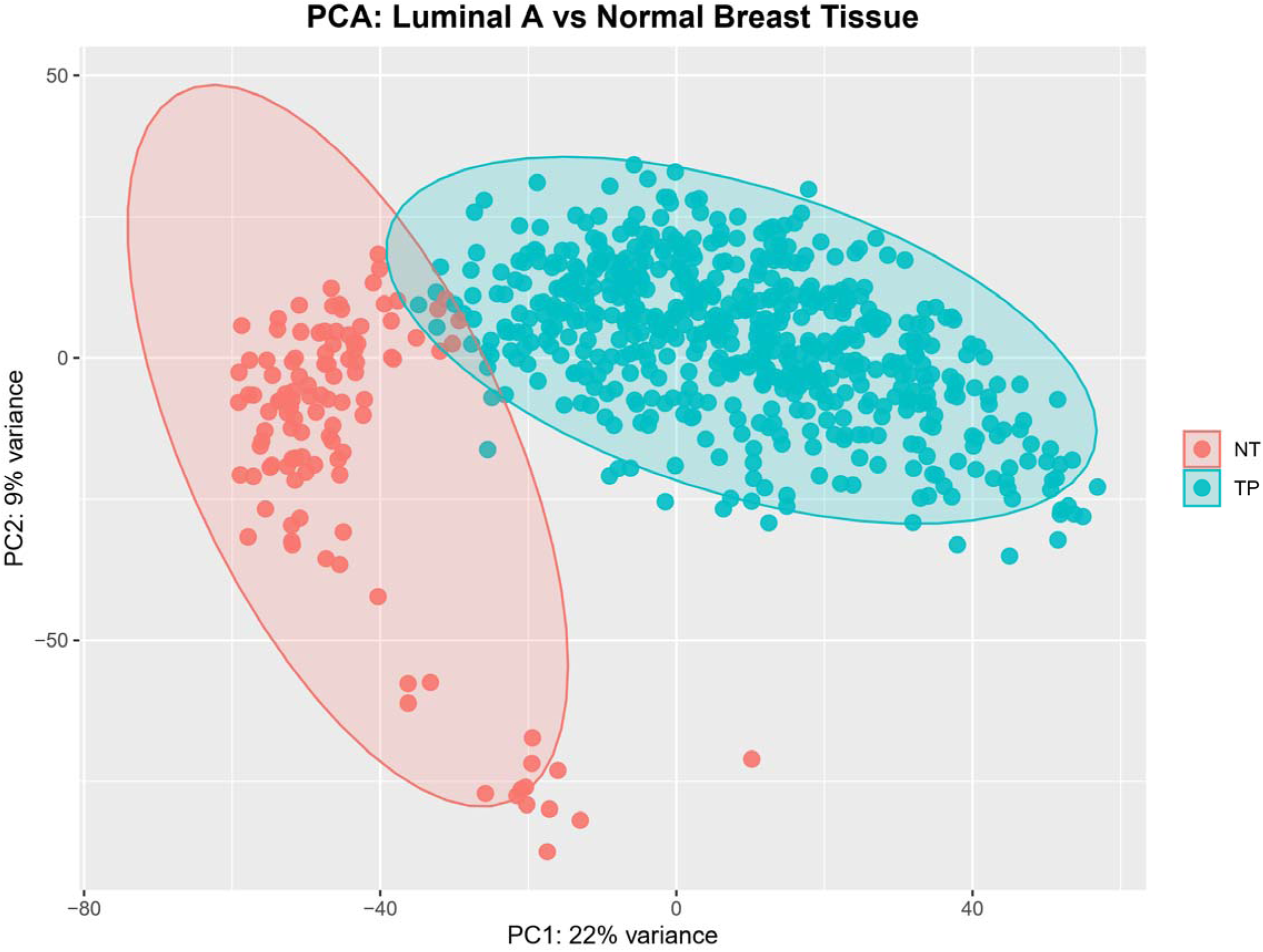
Principal Component Analysis (PCA) of Luminal A and Normal Breast Tissue samples. Inside this graphical map, the grouping of Normal Tissue (NT, red) and Primary Tumor (TP, blue) categories is shown based on patterns found in gene expression profiles of biological specimens. Scientific experts claim that the spatial layout reflects biological differences which exist between the samples. Many people believe that the initial two components, PC1 and PC2, explain 22% and 9% of the overall variation. Colored areas display 95% confidence ellipses for every clinical group because these shapes represent statistical certainty. This PC1 reveals that gene expression is primarily influenced by the condition of the tissue. Using significance thresholds of |log2FC| > 0.5 and padj < 0.05 produced the volcano plot, because the investigative process needed to find the entire amount of 11,973 differentially expressed genes. Within this group, 6,798 genes were significantly upregulated while 5,175 were downregulated in TP compared to NT. It has been observed that *ITGB1* was localized to the significant region of the volcano plot because of substantial downregulation (log2FC = -0.84, padj = 2.31e-29) [Fig 2]. A distinct transcriptomic signature differentiating the two cohorts was revealed when a hierarchical clustering heatmap was generated using the 40 most significant DEGs with ITGB1. Two dominant gene clusters drive this global expression pattern, and ITGB1 is mapped into the significantly downregulated cluster within these groups. Experts claim that log10-transformed base mean annotations confirmed that ITGB1 showed strong baseline expression across the whole collection of information, which caused the advancement of *ITGB1* to pathway enrichment analysis [Fig 3].

**Fig 2.**
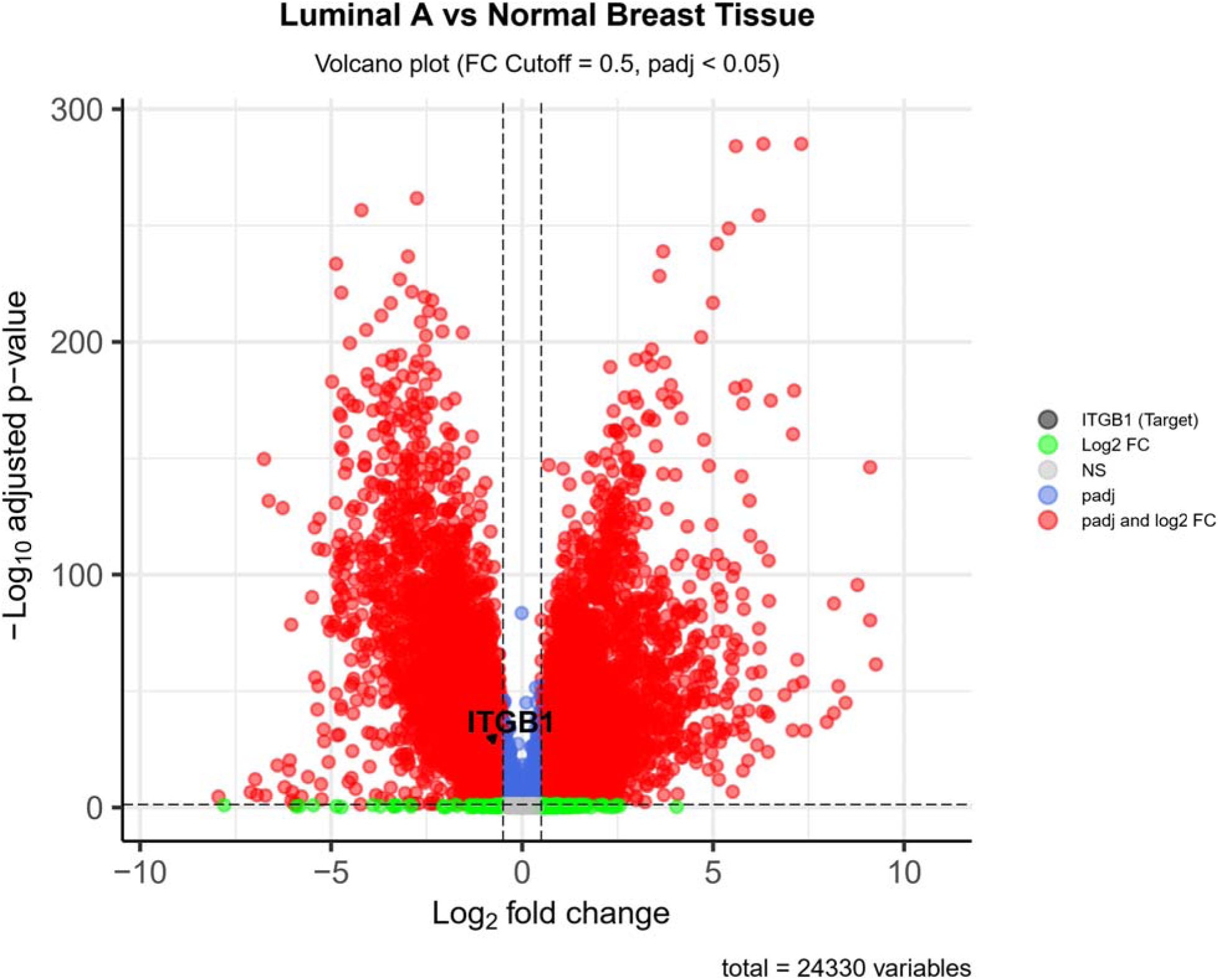
Differentially expressed genes (DEGs) from Luminal A primary tumors vs. normal breast tissue shown as a volcano plot. Genes are searched according to log2 fold change (x-axis) and -log10 adjusted p-value (y-axis). Dashed lines indicate thresholds for significance (|log2FC| > 0.5 and padj < 0.05). In this figure, red color indicates significant DEGs, and the tumor specific gene ITGB1 is shown to be significantly downregulated.

**Figure 3.**
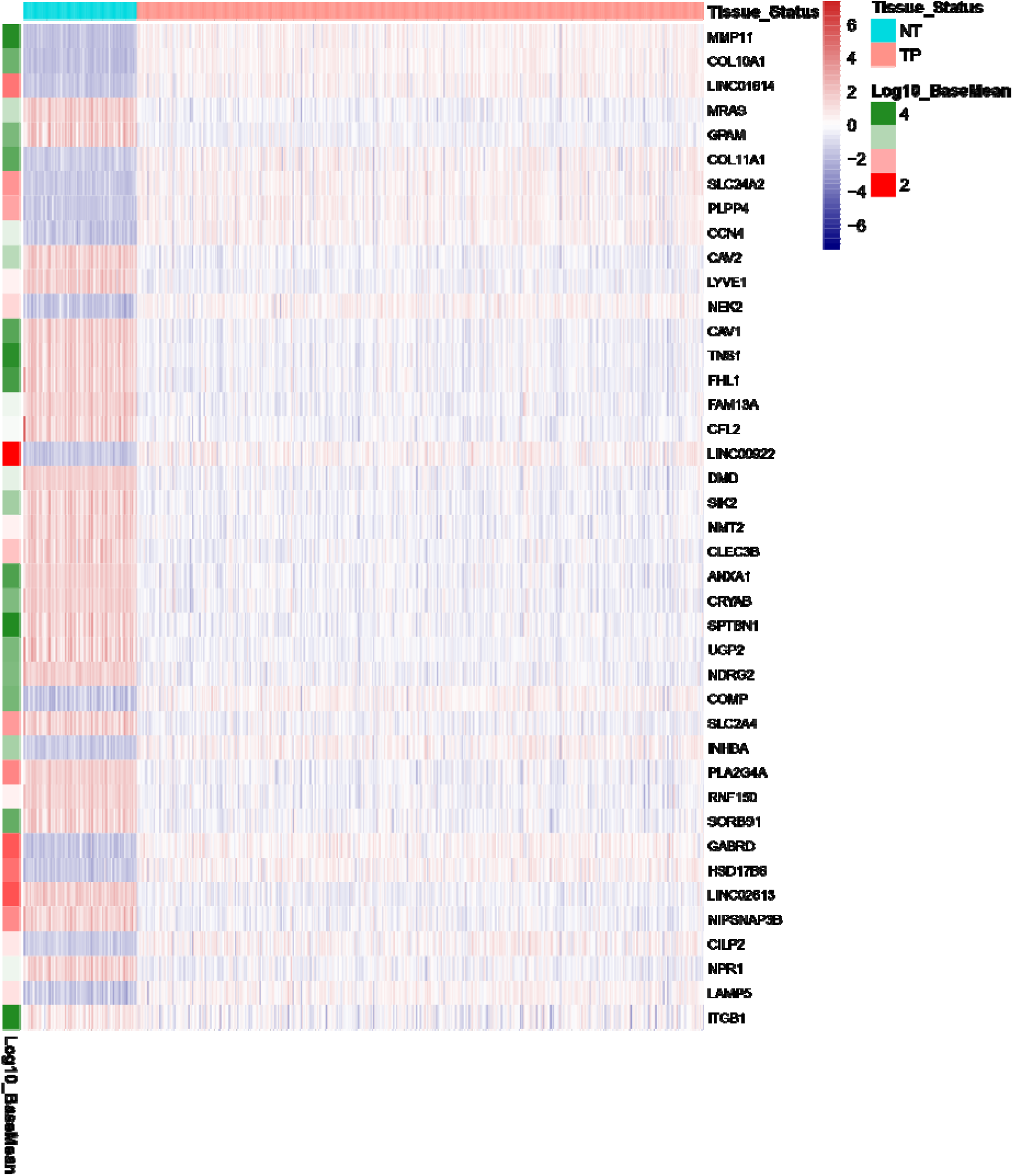
Hierarchical clustering heatmap for the top 40 relevant DEGs and ITGB1. Each column displays a normal tissue sample (NT) represented in blue, or a primary tumor sample (TP) represented in red. Each row represents a gene. The gradient in the heatmap display represent levels of gene expression with blue indicating levels that are downregulated and red/brown indicating levels that are upregulated. An additional annotation track includes the log10 transformed base mean expression for each gene, which shows that ITGB1 has substantial baseline expression and clusters together with the transcripts which are significantly downregulated.

### 3.2. Functional Enrichment and Survival Analysis

The functional enrichment analysis showed the presence of important biological processes enriched with DEGs. In the dot plot (Fig. 4) the top 10 enriched GO terms included processes related to cellular movement and microenvironment remodeling including the terms: “taxis,” “chemotaxis,” “leukocyte migration,” “extracellular matrix organization,” “external encapsulating structure organization,” and “extracellular structure organization.” The cnetplot (fig. 5) analyzed ITGB1 as a crucial node with other interacting processes and mapped the interactions with complexity. The incorporation of transcriptomic data (log2FC) into the cnetplot elucidated the expression of the genes in a continuous color gradation where green indicated an increase in expression and red indicated a decrease. The mapping of the process illustrated the importance of ITGB1 in the coordination of processes related to ECM remodeling and migration of cells.

**Fig 4.**
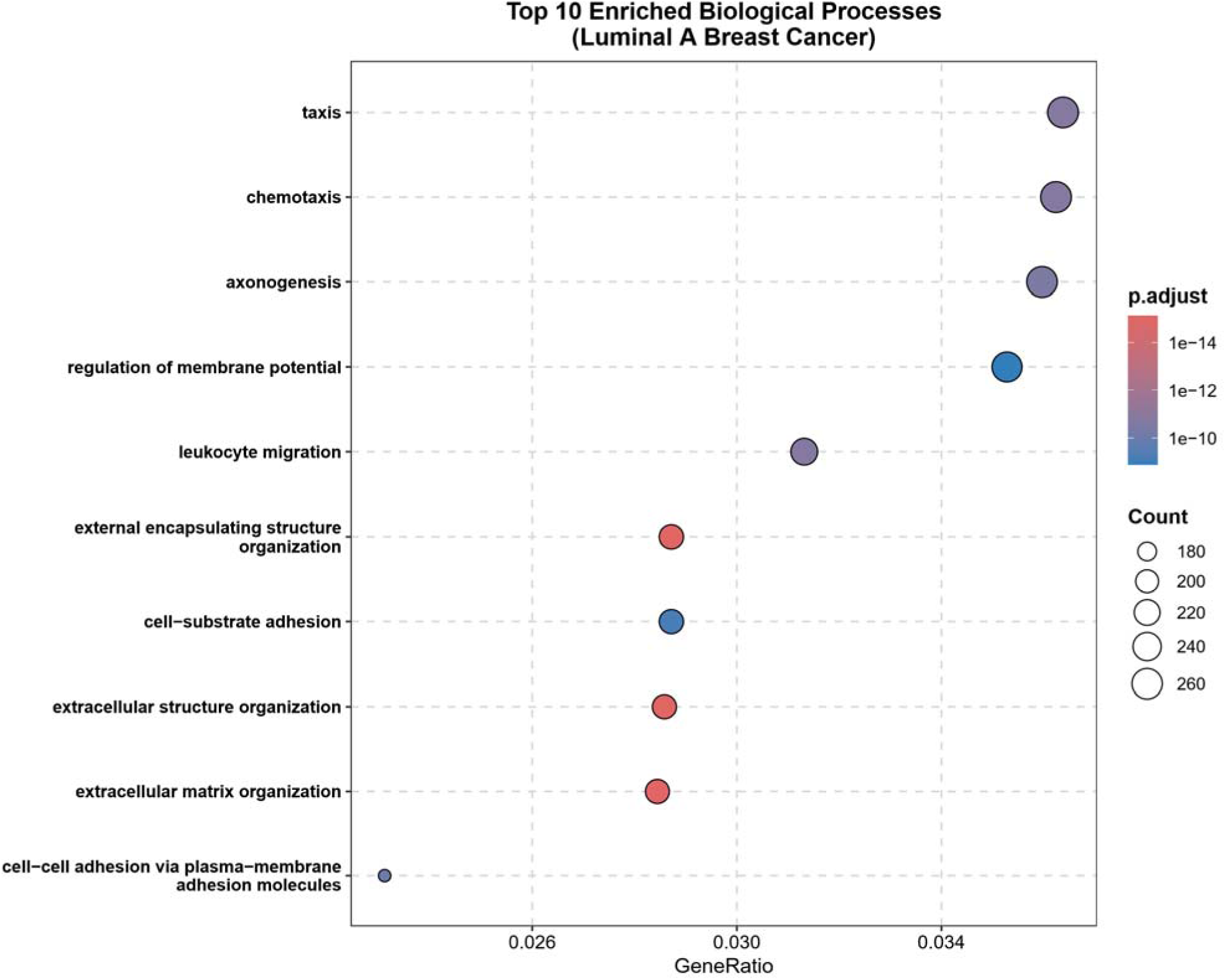
Dot plot of the top 10 enriched Gene Ontology (GO) Biological Processes. This plot shows the top 10 GO Biological Processes that are most highly associated with differentially expressed genes in the Luminal A breast cancer. Each procedure is represented by a colored dot which is Classified based on the GO Biological Processes, and the length of the dot is determined by the number of genes (Count) included in that process. The red to blue gradient indicates the adjust p-value with our focus on the most significant red colors. The x-axis is represented by GeneRatio.

**Fig 5.**
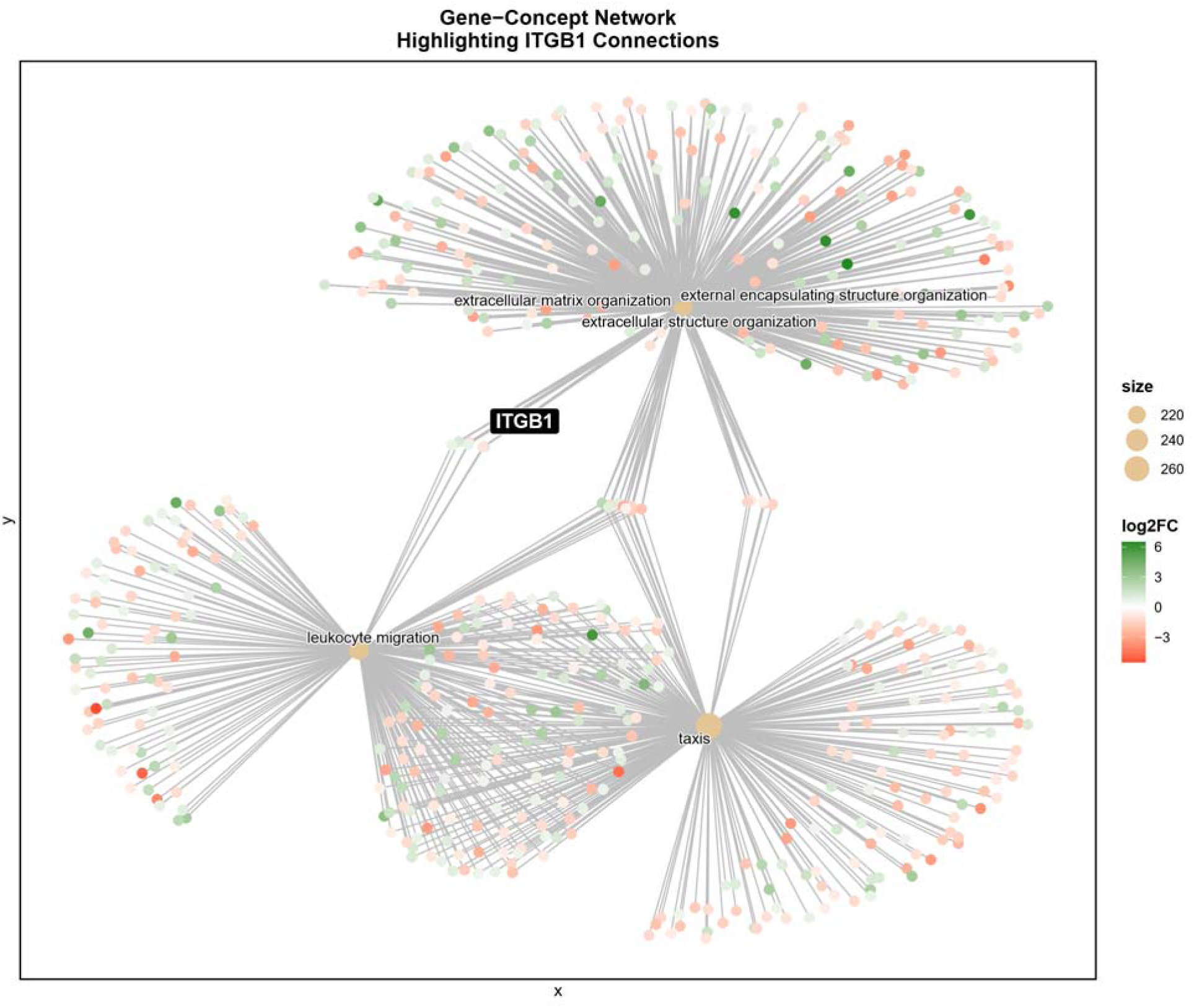
the cnetplot for the network visualization. By way of this cnetplot can see how particular DEGs are tied to the most prominent enriched biological processes. A visual gradient in gene expression is given by the node colors, which correspond to log2FoldChange values; upregulated genes are shown in green and downregulated ones in red. The network makes it plain that ITGB1 is a key bridging node, underscoring its importance in the coordination of cellular migration and the organization of extracellular structure.

the Kaplan-Meier survival plot (Fig 6) curve evaluating the prognostic value of ITGB1 (FNRB) in Luminal A breast cancer. The analysis shows that the high expression of ITGB1 (red line) is significantly associated with worse survival probability compared with the low expression group (black line). This clinical correlation further supports the hypothesis that ITGB1 overexpression in specific tumor subpopulations is strongly associated with disease progression and poor clinical outcomes and strengthens its choice as the primary therapeutic target for downstream BPP design.

**Fig. 6.**
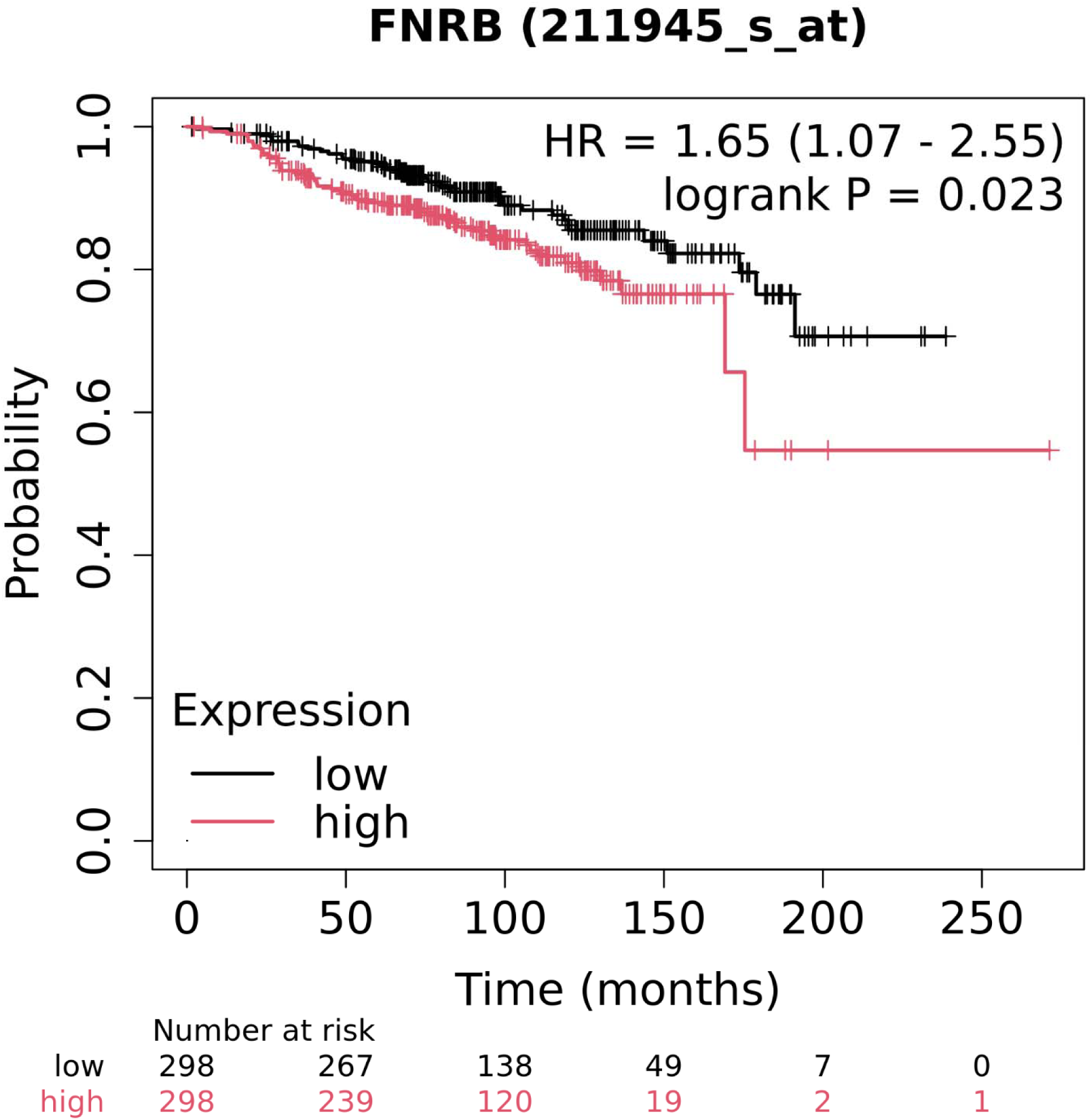
Kaplan-Meier survival curve of ITGB1 (FNRB) in Luminal A breast cancer for prognosis value evaluation. The analysis indicates that high expression of ITGB1 is significantly associated with a lower survival probability compared to the low expression cohort . HR was 1.65 with logrank P = 0.023 confirming statistical significance.

### 3.3. Molecular Docking and Mapping

To evaluate the output, the docking models were ranked on the basis of energy scores and cluster size (see Table 1). For further structural work we chose Cluster 2, as it had the best thermodynamic profile with a weighted score of -839.4 and it had 56 members. It is worth noting that this cluster was in an unusually stable state; the lowest weighted score and the center weighted score are one and the same. The structural clustering and thermodynamic evaluation of the FLO11-ITGB1 docking models are presented in Table 1. This table displays the top 10 clusters generated by the ClusPro server, ranked initially based on population size (number of members). The binding affinity is evaluated using a balanced energy coefficient model, calculated as E = 0.40 E_rep_ - 0.40 E_att_ + 600 E_elec_ + 1.00 E_DARS_. The scoring function here yields a final weighted score that is a dimensionless sum of the repulsive, attractive, electrostatic and desolvation (DARS) energy terms; it is not given in absolute thermodynamic units. We have made an explicit choice to use Cluster 2 as the biomimetic template for what follows in the analysis on the strength of its overall thermodynamic profile. With a lowest weighted score of - 839.4, it is by far the most favorable. The fact that the identical center and scores are found in this cluster is a clear sign of a conformational binding funnel that is both structurally representative and very stable.

**Table 1.** Ranking results of docking models based on energy scores and cluster sizes.

| **Clusters** | **Members** | **Center weighted scores** | **Lowest weighted score** |
|---|---|---|---|
| **0** | 73 | -735.6 | -812.1 |
| **1** | 66 | -802.5 | -811.8 |
| **2** | 56 | -839.4 | -839.4 |
| **3** | 50 | -738.8 | -798.9 |
| **4** | 45 | -787.3 | -787.3 |
| **5** | 44 | -646.4 | -778.6 |
| **6** | 34 | -749.8 | -804.6 |
| **7** | 33 | -787.2 | -787.2 |
| **8** | 28 | -767.3 | -767.3 |
| **9** | 28 | -648.7 | -782.1 |

To characterize these intermolecular interactions, a 2D interaction map (Fig. 6a, b) generated using LigPlot+ (v2.3.1) identified the key residues from both proteins that contribute to the binding interface. Detailed analysis of the selected docking cluster (Cluster 2) showed that *FLO11* interacts with some important *ITGB1* residues, including Asp226, Lys269, and Asp295, all of which are located within the βI domain. Although these residues are not directly involved in the metal ion-dependent adhesion site (MIDAS), structural changes in this region could potentially be transmitted to the MIDAS motif through local interaction networks. *FLO11* also interacts with residues such as Phe262, Glu327, and Leu328 in the hybrid domain. Because the βI and hybrid domains are functionally coupled during integrin activation, FLO11 binding in this region may influence the overall conformational dynamics of ITGB1. Taken together, these findings suggest that FLO11 binding could interfere with the structural rearrangements required for proper extension of the I-EGF1 region and, consequently, with downstream signal transduction.

**Figure 6a.**
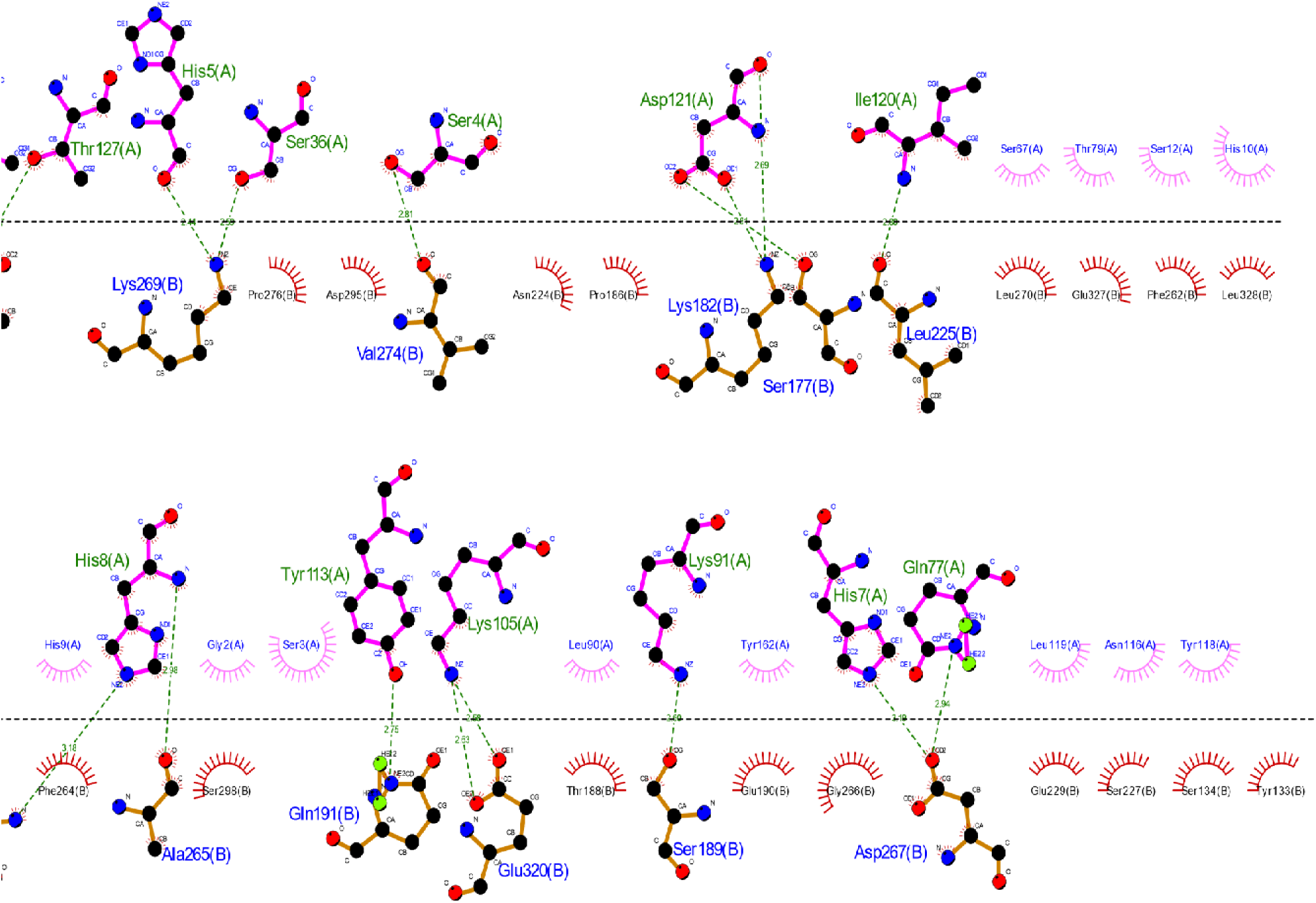
Two-dimensional interaction map of the primary *FLO11*-*ITGB1* binding interface (Domain 1). The LigPlot+ diagram delineates the extensive hydrogen bonding network (green dashed lines) and hydrophobic contacts (red semi-circles) derived from the optimal docking model (Cluster 2). Critical interfacial residues on the ITGB1 receptor, notably Asp226, Lys269, Ala265, and Gln191, establish strong thermodynamic coupling with the FLO11 chain. Characterizing these dense, continuous interaction patches is essential for establishing the precise structural blueprint required to engineer high-affinity biomimetic polypeptides.

**Figure 6b.**
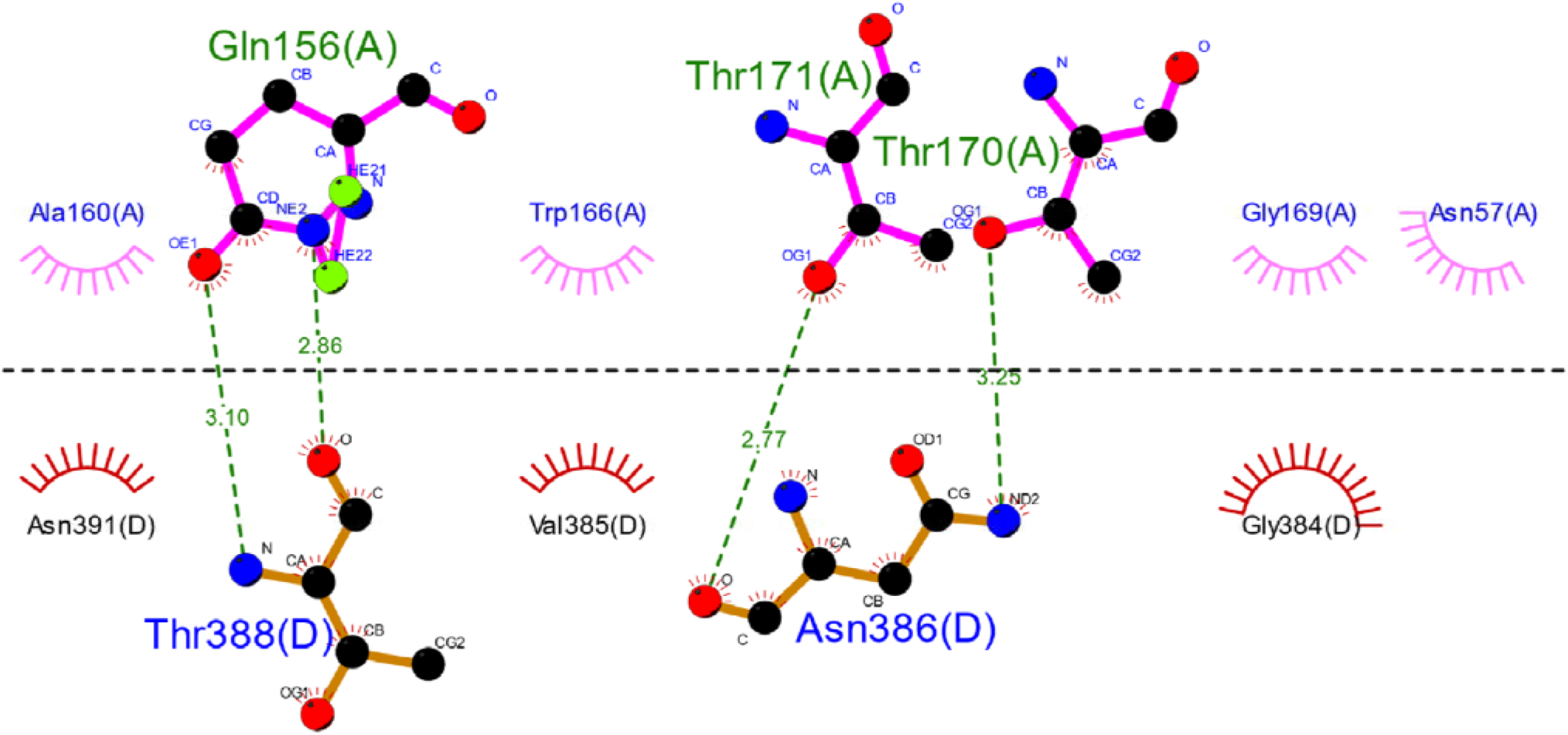
Two-dimensional interaction profile of the secondary binding interface (Domain 2). The LigPlot+ diagram delineates the specific network of hydrogen bonds and hydrophobic contacts stabilizing this distinct region of the docking complex. Key hydrogen bonding interactions (green dashed lines) are established between Gln156 and Thr170/Thr171 of Chain A and residues Thr388 and Asn386 of Chain D. These focal interactions, reinforced by adjacent hydrophobic residues (red semi-circles) such as Trp166 and Ala160, contribute significantly to the overall structural rigidity and specificity required for the optimal biomimetic template desi Furthermore, a 3D interaction map of selected cluster (cluster 2 ) was constructed using PyMOL (v3.1.1), explicitly highlighting the involved residues of ITGB1 in purple and the interacting FLO11 residues in red (Fig 7).

**Fig 7.**
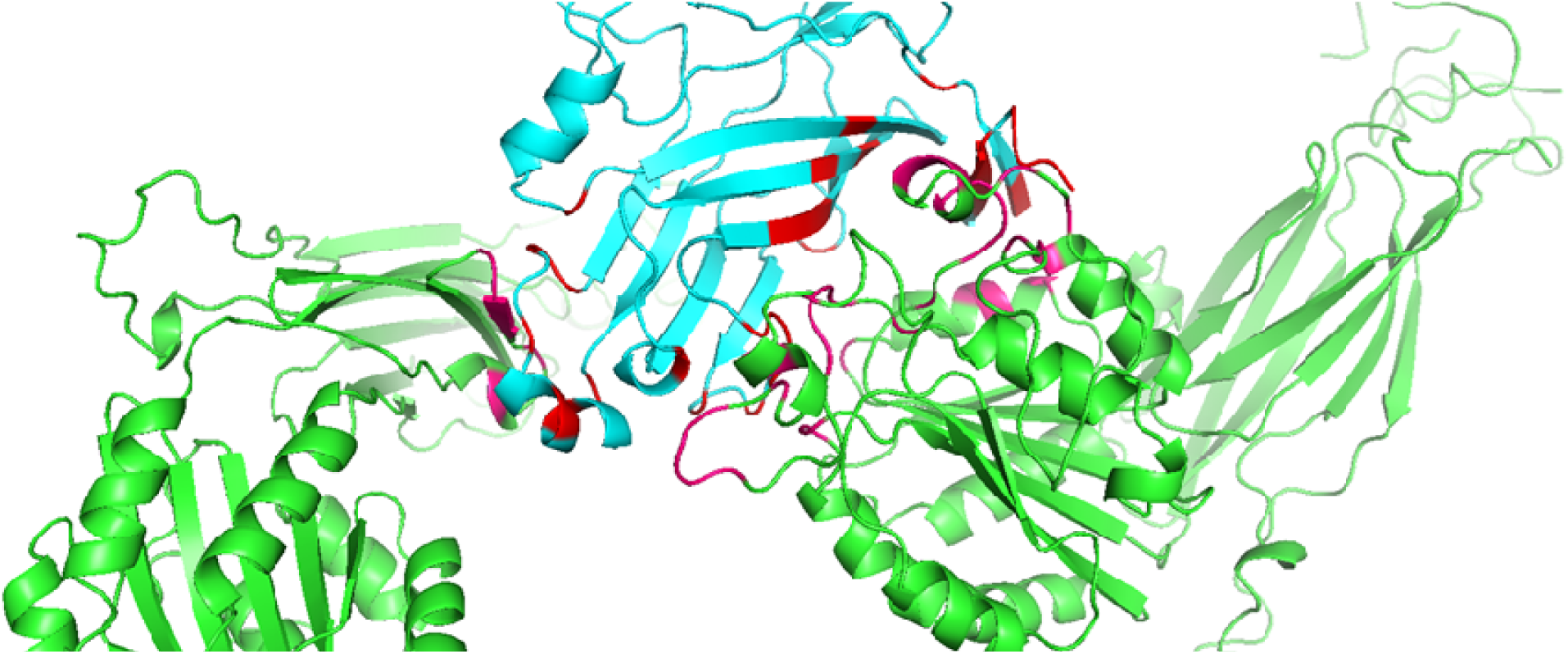
3D structural mapping of the Cluster 2 interface. The PyMOL visualization displays the optimal binding pose between *ITGB1* and *FLO11*. Residues involved in the 20 identified hydrogen bonds are mapped in purple (*ITGB1*) and red (*FLO11*), demonstrating robust intermolecular interactions.

Quantitative analysis of this interface (Table 2) identified a total of 14 hydrogen bonds. Table 2 shows an analysis of intermolecular interactions at the optimal FLO11-ITGB1 docking interface (Cluster 2). The table lists hydrogen bonds and salt bridges that hold the complex together with distances ranging from 2.58 to 3.25 Å. Two strong electrostatic salt bridges, Lys182-Asp121 and Glu320-Lys105 are important for giving the biomimetic template a rigid structure. Many hydrophobic contacts appear across both FLO11-ITGB1 domains and these contacts help to strengthen the binding interface. Intermolecular interactions are therefore key, to the stability of this complex. The hydrogen-bond distances ranged from 2.34 to 3.25 Å, indicating highly favorable intermolecular interactions and robust structural stability of the docked conformation.

**Table 2.** Table 2 lists hydrogen bonds and salt bridges with distances in the range of 2.58 to 3.25 Å.

| **ITGB1 Residue** | **FLO11 Residue** | **Interaction Type** | **Distance (Å)** |
|---|---|---|---|
| Thr 388 (Chain D) | Gln 156 | Hydrogen Bond | 2.86 , 3.10 |
| Asn 386 (Chain D) | Thr 171 | Hydrogen Bond | 2.77 |
| Asn 386 (Chain D) | Thr 170 | Hydrogen Bond | 3.25 |
| Asp 226 (Chain B) | Thr 129 | Hydrogen Bond | 3.09 |
| Asp 226 (Chain B) | Thr 127 | Hydrogen Bond | 2.73 , 2.99 |
| Lys 269 (Chain B) | His 5 | Hydrogen Bond | 2.84 |
| Lys 269 (Chain B) | Ser 4 | Hydrogen Bond | 2.69 |
| Val 274 (Chain B) | Asp 121 | Hydrogen Bond | 2.81 |
| Lys 182 (Chain B) | Asp 121 | Salt Bridge | 2.64 |
| Ser 177 (Chain B) | Asp 121 | Hydrogen Bond | 2.89 |
| Leu 225 (Chain B) | Ile 120 | Hydrogen Bond | 2.89 |
| Ile 299 (Chain B) | His 8 | Hydrogen Bond | 3.18 |
| Ala 265 (Chain B) | His 8 | Hydrogen Bond | 2.98 |
| Gln 191 (Chain B) | Tyr 113 | Hydrogen Bond | 2.75 |
| Glu 320 (Chain B) | Lys 105 | Salt Bridge | 2.63 , 2.69 |
| Ser 189 (Chain B) | Lys 91 | Hydrogen Bond | 2.58 |
| Asp 267 (Chain B) | His 7 | Hydrogen Bond | 3.19 |
| Asp 267 (Chain B) | Gln 77 | Hydrogen Bond | 2.94 |

### 3.4. Deep Learning-Guided Biomimetic Polypeptide Screening

The deep learning 3D-CNN pafnucy model predictions demonstrated a highly favorable pK_d_/pK_i_ spectrum across the dataset, with predicted scores ranging from 5.57 to 7.24. The mean predicted score was 6.56, highlighting a consistently strong baseline of interaction derived from the *FLO11* biomimetic template. The top 10 peptide candidates, ranked by their binding scores, are presented in Table 3. Among these, BPP-1 (Biomimetic polypeptide 1) emerged as the most promising candidate, achieving the highest pK_d_/pK_i_ score of 7.24. To further confirm the structural viability of this top-ranked candidate, the optimal docked conformation of BPP-1 in complex with the *ITGB1* receptor was mapped in 3D (Fig 8).

**Fig 8.**
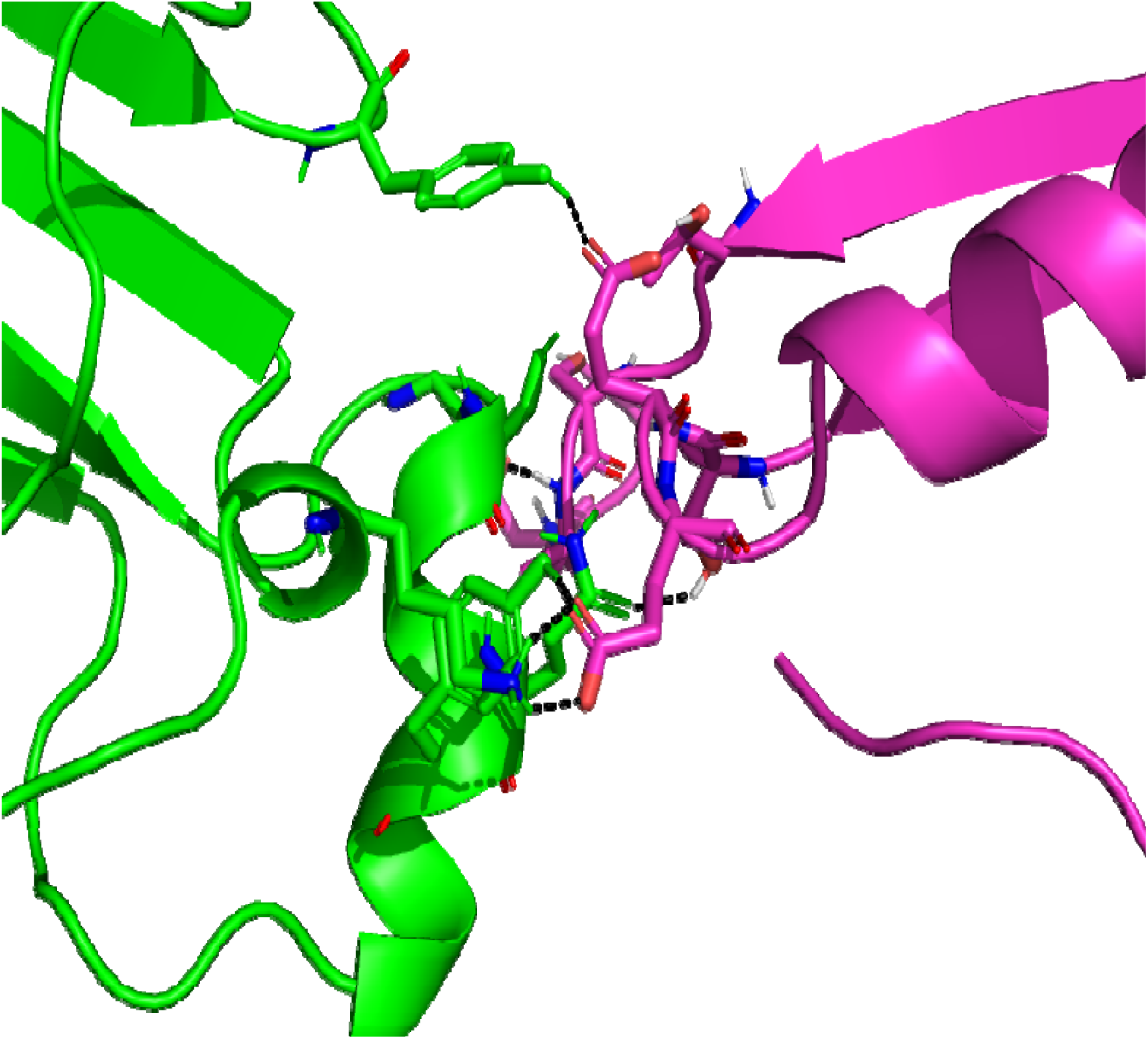
Structural mapping of the optimal binding pose for the BP-1 peptide in complex with *ITGB1*. The 3D model highlights the successful docking of the BP-1 peptide (magenta) into the target interface of the ITGB1 receptor (green). Residues actively involved in the interaction are displayed as sticks with heteroatoms colored by element (oxygen: red, nitrogen: blue). Critical intermolecular hydrogen bonds, responsible for the stability of the docked complex, are explicitly marked with black dashed lines.In conclusion, this study successfully integrated comprehensive transcriptomic profiling with advanced structural bioinformatics to evaluate and target ITGB1, a receptor recognized for its pivotal role in cancer progression. Our initial differential expression and functional enrichment analyses precisely validated the significant dysregulation of ITGB1 within the Luminal A dataset, confirming its position as a critical regulatory node deeply integrated into ECM remodeling and cellular migration pathways. Targeting this specific receptor, our structure-based screening and deep learning 3D-CNN evaluations identified highly favorable biomimetic polypeptide (BPP) candidates derived from the FLO11 template. Detailed sequence and spatial characterization of the top-ranked candidate, BPP-1, revealed a structurally stable, 87-amino acid folded domain capable of robust interaction with the ITGB1 MIDAS motif. Ultimately, these computationally validated polypeptides provide a strong foundational framework, ready for future in vitro truncation, optimization, and experimental validation.Paradoxically, overexpression of *ITGB1* is related to worse survival status despite that in luminal A *ITGB1* is downregulated. To therapeutically target this aggressive phenotype, we designed for domainer BPP domainer which interacts with MIDAS motif-related. These engineered BPP designed to interact either directly with MIDAS-coordinating residues or allosterically with adjacent topological regions. due to this interaction steric hindrance may happen which result to disrupting heterodimerization the integrin subunits [47]. Consequently, this intervention is expected to prevent the proper heterodimerization of integrin subunits, effectively neutralizing *ITGB1*-mediated oncogenic signaling pathways.

**Table 3.** Top 10 biomimetic peptide candidates ranked by pafnucy 3D-CNN affinity predictions. All listed candidates successfully passed the structural screening, with sequences strictly excluding any amino acid gaps within the 5-Å proximity constraint. BPP denotes Biomimetic Polypeptides

| Peptide ID | Computational model ID | Predicted pK<sub>d</sub>/pK<sub>i</sub> scores | Sequence | N.R |
|---|---|---|---|---|
| BPP-1 | ligand_ML_model.006.01 | 7.24 | DAGFHFAGDGKLGGIVLPNDGQCHLENNMYTMSHYYDYPSIAHLVQKLSENNIQTIFAVTEEFQPVYKELKNLIPKSAVGTLSANSS | 87 |
| BPP-2 | ligand_ML_model.004.18 | 7.00 | VMPYISTTPAKLRNPCTSEQNCTTPFSYKNVLSLTNKGEVFNELVGKQRISGNLDSPEGGFDAIMQVAVCGSLIGWRNVTRLLVFSTDAGFHFAGDGKLGGIVLPNDGQCHLENNMYTMSHYYDYPSIAHLVQKLSENNIQTIFAVTEEFQPVYKELKNL | 160 |
| BPP-3 | ligand_ML_model.004.09 | 6.99 | MPYISTTPAKLRNPCTSEQNCTTPFSYKNVLSLTNKGEVFNELVGKQRISGNLDSPEGGFDAIMQVAVCGSLIGWRNVTRLLVFSTDAGFHFAGDGKLGGIVLPNDGQCHLENNMYTMSHYYDYPSIAHLVQKLSENNIQTIFAVTEEFQPVYKELKNL | 159 |
| BPP-4 | ligand_ML_model.000.15 | 6.99 | MPYISTTPAKLRNPCTSEQNCTTPFSYKNVLSLTNKGEVFNELVGKQRISGNLDSPEGGFDAIMQVAVCGSLIGWRNVTRLLVFSTDAGFHFAGDGKLGGIVLPNDGQCHLENNMYTMSHYYDYPSIAHLVQKLSENNIQTIFAVTEEFQPVYKELKNL | 159 |
| BPP-5 | ligand_ML_model.002.14 | 6.99 | MPYISTTPAKLRNPCTSEQNCTTPFSYKNVLSLTNKGEVFNELVGKQRISGNLDSPEGGFDAIMQVAVCGSLIGWRNVTRLLVFSTDAGFHFAGDGKLGGIVLPNDGQCHLENNMYTMSHYYDYPSIAHLVQKLSENNIQTIFAVTEEFQPVYKELKNL | 159 |
| BPP-6 | ligand_ML_model.004.28 | 6.94 | PYISTTPAKLRNPCTSEQNCTTPFSYKNVLSLTNKGEVFNELVGKQRISGNLDSPEGGFDAIMQVAVCGSLIGWRNVTRLLVFSTDAGFHFAGDGKLGGIVLPNDGQCHLENNMYTMSHYYDYPSIAHLVQKLSENNIQTIFAVTEEFQPVYKELKNL | 158 |
| BPP-7 | ligand_ML_model.000.18 | 6.87 | LIGWRNVTRLLVFSTDAGFHFAGDGKLGGIVLPNDGQCHLENNMYTMSHYYDYPSIAHLVQKLSENNIQTIFAVTEEFQPVYKELKNLIPKSAVGTLSANSSNVIQLIIDAYNSLSSEVILENGKLSE | 128 |
| BPP-8 | ligand_ML_model.000.20 | 6.86 | DLSYSMKDDLENVKSLGTDLMNEMRRITSDFRIGFGSFVEKTVMPYISTTPAKLRNPCTSEQNCTTPFSYKNVLSLTNKGEVFNELVGKQRISGNLDSPEGGFDAIMQVAVCGSLIGWRNVTRLLVFSTDAGFHFAGDGKLGGIVLPNDGQCHLENNMYTMSHYYDYPSIAHLVQKLSENNIQTIFAVTEEFQPVYKELKNLIPKSAVGTLSANSSNVIQLIIDAYNSLSSEVILENGKLSEGVTISYKSYCKNGVNGTGE | 261 |
| BPP-9 | ligand_ML_model.004.23 | 6.77 | AKSCGECIQAGPNCGWCTRCDDLEALKKKGCPPDDIENPRGSKDIKKNKNVTNRSKGTAEKLKPEDIHQIQPQQLVLRLRSGEPQTFTLKFKRAEDYPIDLYYLMDLSYSMKDDLENVKSLGTDLMNEMRRITSDFRIGFGSFVEKTVMPYISTTPAKLRNPCTSEQNCTTPFSYKNVLSLTNKGEVFNELVGKQRISGNLDSPEGGFDAIMQVAVCGSLIGWRNVTRLLVFSTDAGFHFAGDGKLGGIVLPNDGQCHLENNMYTMSHYYDYPSIAHLVQKLSENNIQTIFAVTEEFQPVYKELKNLIPKSAVGTLSANSSNVIQLIIDAYNSLSSEVILENGKLSEGVTISYKSYCKNGVNGTGENGRKCSNISIGDEVQFEISITSNKCPKKDSDSFKIRPLGFTEEVEVILQYICECE | 351 |
| BPP-10 | ligand_ML_model.002.01 | 6.77 | AKSCGECIQAGPNCGWCTRCDDLEALKKKGCPPDDIENPRGSKDIKKNKNVTNRSKGTAEKLKPEDIHQIQPQQLVLRLRSGEPQTFTLKFKRAEDYPIDLYYLMDLSYSMKDDLENVKSLGTDLMNEMRRITSDFRIGFGSFVEKTVMPYISTTPAKLRNPCTSEQNCTTPFSYKNVLSLTNKGEVFNELVGKQRISGNLDSPEGGFDAIMQVAVCGSLIGWRNVTRLLVFSTDAGFHFAGDGKLGGIVLPNDGQCHLENNMYTMSHYYDYPSIAHLVQKLSENNIQTIFAVTEEFQPVYKELKNLIPKSAVGTLSANSSNVIQLIIDAYNSLSSEVILENGKLSEGVTISYKSYCKNGVNGTGENGRKCSNISIGDEVQFEISITSNKCPKKDSDSFKIRPLGFTEEVEVILQYICECE | 421 |

Despite the transcriptomic DGE analysis and finding the BPP target, molecular docking and deep learning-guided prediction of binding affinity, our study primarily relies on static conformational snapshots. The absence of molecular dynamics (MD) simulations limits the potential fully characterization the long-term thermodynamics stability and dynamics behavior of *ITGB1*-BPP complexes. Plus, the therapeutic efficacy of these in silico derived candidates requires rigorous validation. Furthermore, future in vitro and in vivo studies are necessary to confirm the computational-aided results. From a drug delivery perspective, the clinical translation of BPPs faces inherent pharmacokinetic barriers. The substantial size of these molecules such as the 87-aa (amino acid) BPP-1, may present challenges related to proteolytic degradation, immunogenicity, and restricted penetration within the dense tumor microenvironment [48]. One of the main strengths of this study is the complete end-to-end analytical pipeline that provides a solid basis for computational drug design in clinical reality. We therefore designed our study with a hypothesis-driven frame and strategically chose *ITGB1* based on its established oncogenic role in literature, followed by validation of its specific pathological dysregulation in Luminal A subtype [49] using bulk RNA-Seq analysis of TCGA cohorts and Kaplan-Meier survival metrics. Based on this clinical rationale, the combination of a cross-species biomimetic strategy is a major molecular innovation; we strategically repurposed the structural architecture of the Saccharomyces-derived *FLO11* adhesion domain to antagonize competitively the human *ITGB1* MIDAS motif. Moreover, we imposed very strict spatial constraints in our computational extraction of these interacting domains. To guaranty that biomimetic candidates, preserve realistic and contiguous 3D conformations without unviable gaps in space, strict sequence continuity was imposed, and residues were limited to within 5-Å distance of the receptor interface. A significant analytical advantage to improve the selection process was the assessment of these scaffolds by the Pafnucy 3D-Convolutional Neural Network (3D-CNN). This deep learning framework computed binding affinities (pKd/pKi) from serialized spatial and atomic features, indicating a much more precise evaluation of non-covalent interaction dynamics, beyond the static docking scores. Our results are well in line with the changing scenario of integrin-targeted cancer therapeutics. In the past, the key drugs for blocking integrin signaling have been monoclonal antibodies or canonical short peptides, but modern cancer research is moving toward larger, more structurally stable engineered scaffolds for improved binding specificity and interface coverage. Our novel use of the FLO11 template from Saccharomyces fits perfectly into the emerging bioengineering paradigm of exploiting host-microbe interactomes and cross-domain structural homology for rational drug design. In the future, it is important that the main direction for research should be shifted from the in silico predictions to the experimental validation. The immediate next steps to be done is to perform Molecular Dynamics (MD) simulations to assess the dynamic thermodynamic stability of the ITGB1-polypeptide complexes in a solvated environment over an extended trajectory. In vitro synthesis and systematic truncation of the sequences of the best candidates, in particular BPP-1, will be critical after computational refinement to identify the minimal active pharmacophore. Ultimately, to definitively translate these computationally derived biomimetic polypeptides into viable therapeutic agents, comprehensive functional assays assessing cellular migration, extracellular matrix adhesion and invasion in Luminal A breast cancer cell lines will be required.

## Author contributions

MR , AB and LZ: wrote the main manuscript text, MR and LZ: prepared the pictures. MR and LZ performed all analyses and modeling. LZ and MR Study design and supervision of in silico. MY, LZ and NG, Editing and supporting. All authors contributed to the manuscript through discussions, revisions, and final approval.

## Acknowledgements

For the support that was given by Islamic Azad University, Qazvin Branch.

## Ethical approval

Not required

## Data availability statement

The datasets generated during and/or analyzed during the current study are available from the corresponding author on reasonable request

